# Beyond Informative Choice: Dorsomedial striatum modulates the expression of learned reward associations

**DOI:** 10.64898/2026.11.30.770285

**Authors:** Diego Lievano Parra, Cedar Wilson, Ashley Schlipp, Sun Kim, Valeria V. González

**Author notes:** Corresponding author: Valeria V. González.

## Abstract

Non-instrumental information influences choice even when it cannot change outcomes, but the contribution of subcortical regions such as the dorsomedial striatum (DMS) remains unclear. Long-Evans rats were trained to choose between informative and non-informative alternatives, where the informative alternative yield less reward. We examined choice preferences, response rates during subsequent cue presentation (S+, S−, and S3), and trial-by-trial relationships between choice, response latency, and previous reward. Rats received either chemogenetic inhibition using CamKII-hM4Di DREADDs or excitotoxic lesions in the DMS. DMS inhibition did not change overall informative choice relative to controls. However, it reduced responses during cue presentation, an effect also observed following lesions. Trial-by-trial analyses revealed that informative choice declined from late training to CNO testing in hM4Di animals. In controls, longer response latencies were generally associated with lower odds of choosing the informative alternative. During DMS inhibition, this relationship varied with previous choice context, with longer latencies associated with reduced informative choice particularly after an unrewarded non-informative choice. Together, these findings identify response rates during cue presentation as a behavioral dimension sensitive to DMS manipulation. The context-dependent relationship between choice and response latency further reveals how previous experience relates to information-seeking behavior beyond alternative selection alone.

---

In an ever-changing environment, reckoning with uncertainty plays a large role in decision making. Despite individual variation, animals generally tend to avoid uncertain situations. Gaining information reduces uncertainty and can often be used to make better decisions in the future (Daw et al. 2006; Nakamura and Komatsu 2019; Nakamura 2022). Interestingly, many animals seek out information even when it cannot be used to influence a future outcome or make a better choice in the future; this phenomenon is called non-instrumental information seeking (Bromberg-Martin and Monosov 2020; Kelly and Sharot 2021; Ajuwon et al. 2025). This behavior is most commonly studied by employing a variation of the suboptimal choice task (González et al., 2023; McDevitt et al., 2016; Zentall, 2016). In this task, an individual is given a choice between two options; an informative (info) and a non-informative (no info) option. Overall, the info option is reinforced at a lower rate than the no info option; however, the info option is also accompanied by two informative cues, which indicate whether or not that trial will be rewarded. If the no info option is chosen, another cue that has no predictive capacity is given-therefore providing the individual with no information about the outcome of the trial.

Evidence from nonhuman primates has implicated cortico–basal ganglia networks in information seeking, including dorsal striatal and pallidal regions that anticipate opportunities to obtain information (White et al. 2019; Bromberg-Martin and Monosov 2020). Causal studies in rats further show that neural manipulations can differentially affect the stability of informative choice and responding during reward-associated cues. Despite these advances, the contribution of the anterior dorsomedial striatum remains unclear. This region has been implicated in instrumental action control and learned behavioral organization (Yin et al. 2005; Kono et al. 2023), but whether its manipulation affects informative choice, response rates during cue presentation, or their relationship to previous experience has received limited direct examination.

In terms of subcortical regions, neural recording of LHb in rhesus macaque showed information prediction errors (IPEs) when reward information was unexpectedly (Bromberg-Martin and Hikosaka 2011). White et al. (2019) demonstrated that inhibiting a portion of neurons from the internal-capsule-bordering portion of the dorsomedial striatum in rhesus macaques impaired gaze shifts to seek informative stimuli. In rats, the DMS performs analogous functions to the caudate head in primates (Yin and Knowlton 2006; Lee et al. 2023). Activity in both the DMS and caudate head are associated with goal-directed behaviors, habit formation, motivation, and reward representation (Yin and Knowlton 2006; Balleine and O’Doherty 2010; Kim and Hikosaka 2013; Malvaez and Wassum 2018; Hori et al. 2021). More recently, the DMS has also been associated with behaviors related to risk, irrationality and anxiety (Torres et al. 2016; Schumacher et al. 2021; Casado-Sainz et al. 2022; Jenni et al. 2022; Giovanniello et al. 2025). The DMS is also the major striatal target of both ACC and OFC projections, which have previously been shown to monitor and update information value. Together, these regions make up a large portion of the cortex-BG network (Bromberg-Martin and Monosov 2020). For these reasons, the DMS is an ideal candidate to investigate information seeking behavior in a rodent model.

In the present study, we evaluated whether DMS activity is required for the maintenance and expression of stable choice preferences in Long-Evans rats performing a non-instrumental information-seeking task using DREADDs and lesion.

## Materials and Methods

### Animals

Twenty-four Long Evans rats (*Rattus Norvegicus*), 13 females and 11 males, acquired from Envigo served as subjects. Rats were between 90 and 140 post-natal days at the start of the experiment. They were pair-housed before and single-housed after surgeries in transparent plastic tubs with corn cob bedding and enrichment (cardboard tube, nylon bone and paper crinkles) in a vivarium maintained on a 12-hr light cycle (lights on at 7am). Experiments were conducted during the light portion of the cycle seven days per week. A progressive food restriction schedule was imposed prior to the beginning of the experiment to maintain rats at 85% of their initial free-feeding weights. Water was always available in their home-cages. The procedures used in this experiment were conducted following the guidelines established by the Reed College Institutional Animal Care and Use Committee.

### Viral constructs and neurotoxic lesion

To express DREADDs on putative projection neurons in the DMS, an adeno-associated virus AAV8 driving the hM4Di-mCherry sequence under the CaMKIIa promoter was used (AAV8-CaMKIIa-hM4D(Gi)-mCherry, packaged by Addgene, viral prep #50477-AAV8). A virus without the hM4Di DREADD gene but containing the fluorescent tag enhanced Green Fluorescent Protein, eGFP (AAV8-CaMKIIa-EGFP, packaged by Addgene, viral prep #50469-AAV8) was infused as a null virus control.

To verify the ability of DREADDs to inhibit targeted neurons, Quinolinic acid (Pyridine-2,3-dicarboxylic acid, Thermo Scientific Chemicals) was infused into the DMS of 8 animals, causing permanent damage to the surrounding tissue. This treatment serves as a positive control for DMS inhibition, to which animals treated with inhibitory DREADDs can be compared.

### Behavioral apparatus

#### Operant Boxes

This experiment was conducted with six operant testing chambers (32 cm L x 25.5 cm W x 34 cm H; Med Associates Inc, VT) housed in sound and light attenuating environmental isolation chests. The front and back walls and ceiling of the chambers were clear plexiglass, the side walls were aluminum, and the floors were made of stainless-steel rods measuring 0.5 cm in diameter, spaced 1.5 cm center to center, with a removable pan underneath for cleaning. Each chamber had a sucrose pellet dispenser and cup-style pellet receptacle with an infrared beam and photodetector to record entries. Retractable levers (5 cm wide) were positioned three centimeters on either side of the food niche in the left wall. The chamber was illuminated by a diffuse incandescent light located in the same panel where food was delivered, 2 cm from the ceiling.

Two speakers (ENV-225SM & ENV-224DM, Med Associates Inc, VT) mounted on the right wall of the chamber delivered cues at a volume of 8 dB above background levels. A set of three tones, counterbalanced for each cue, was used for all subjects (for example, S+ = siren cycling between 1,500 and 1,900 Hz at a 0.5 s rate, S-= 1,000 Hz tone, S3 = white noise).

#### Elevated Plus Maze (EPM)

The maze consisted of four arms that were 50 cm long and 10 cm wide, elevated 74 cm off the ground. Two arms were enclosed by 112 cm high walls. The surface of the maze was made of white foam and the walls of the maze were made of black plexiglass. A camera was mounted on a steel bar 103 cm above the maze. Each test was conducted in a different room novel to the rats.

### Surgical procedures

After completing the training phase, rats were anesthetized with isoflurane for bilateral infusion of DMS inhibitory (Gi) DREADDS (AAV8-CaMKIIα-hM4D(Gi)-mCherry, Addgene, Cambridge, MA, viral prep #50477-AAV8), eGFP (AAV8-CaMKIIa-EGFP, Addgene, Cambridge, MA, viral prep #50469-AAV8), or quinolinic acid (QA) at 0.12 M (Thermo Scientific Chemicals). Once unresponsive, each rat was weighed and shaved on the scalp with electric clippers. Rats were then positioned between ear bars on the stereotaxic apparatus with 1-3% isoflurane flowing through the nose cone. A constant-temperature heating pad was used to regulate the animals’ body heat. Carprofen was administered subcutaneously (5 mg/kg) and eye lubricant was applied. The scalp was cleaned with povidone iodine and isopropanol and an incision was made from between the eyes to the ears. Craniotomies were created, and a 26-gauge Hamilton syringe (10 μl, PlasticsOne, Roanoke, VA) was inserted. Animals were infused with bilateral sites of injections in DMS (DREADDs: 0.6 µL at 0.1 µL/min and QA lesion: 0.25 µL at 0.25 µL/min; both using the coordinates AP: +0.7, ML: ±2, DV: -5). All measurements were taken from bregma. After infusion, the injector was left in place for ten additional minutes to allow diffusion. Carprofen was administered for 2 days postoperatively and the health of the animal and wound healing was monitored daily. Chlorhexidine was applied topically to incisions that developed irritation or swelling.

### Drug treatment

Before testing, rats in the DREADD group were given intraperitoneal (i.p.) injections of either vehicle (VEH: 95% saline + 5% DMSO) or ligand clozapine-N-oxide (CNO; 3 mg/kg CNO in 95% saline + 5% DMSO) 20 minutes prior to beginning the behavioral task.

### Behavioral procedure

#### Pretraining

Prior to the first day of training, 10 sucrose pellets were given in the home cage to establish familiarity with the food. On the first day of training, rats learned to eat pellets from the tray by delivering one pellet every 20 ± 15 s. On the second and third days, rats were trained in an autoshaping procedure to press the left and right levers, with one pellet delivered upon each lever press. Each session concluded after 40 pellets had been given or 30 minutes had elapsed. Rats that failed to complete the training after three sessions were handshaped to press the lever by receiving pellets delivered manually when they interacted with and pressed the levers. By the end of pretraining, all rats had successfully completed two consecutive sessions of lever press training.

#### Training of Info Task

The task consisted of 54 trials divided equally in three trial types: Choice, Forced Info and Forced No-Info trials. During Choice, the trial started with both levers extending simultaneously and the houselight turning on. After one lever was pressed, the houselight turned off and the levers retracted. If the lever associated with the Info option was pressed, 20% of the time, an auditory cue (S+) was presented and always ended with the delivery of one sugar pellet; 80% of the time a different auditory cue (S-) was presented that always ended with no pellet. If the NoInfo lever was pressed, a third auditory cue (S3) was presented every time and ended with food 50% of the time. In Forced-Info and Forced-NoInfo trials, the same contingencies were in effect with the exception that only a single lever was presented at a time. An intertrial interval of 10 seconds with no lights or auditory stimuli separated trials. In the first five sessions of training, all auditory cues had a duration of 10 seconds, which was increased to 30 seconds in the sixth session until the end of the experiment. The assignment of sounds to S+, S-, or S3 and the lever side for each option was consistent for each individual but counterbalanced across animals. Each session lasted a maximum of 90 minutes. Rats performed the task for 13 to 15 sessions, with the last two recorded as a measure of baseline preference. Immediately after completing training, rats underwent four testing sessions, with two sessions under CNO and two sessions with VEH, in counterbalanced order, with two washout days in between.

#### Anxiety-like behavior and locomotor activity

Anxiety-like behavior and general locomotor activity was measured using the EPM under CNO and VEH injections (for DREADD animals) and before and after lesion for the QA group. During testing, each rat was placed in the center of the maze, facing towards an open arm, and was allowed to freely explore the maze for 5 minutes. Recordings were independently scored by two trained observers using the XploRat software (Tejada et al. 2017) to count the number of entries made and total time spent on the open arms, closed arms, and center; and the total distance navigated. Behaviors were quantified in terms of frequency and duration.

### Tissue processing

At the conclusion of the experiment, rats were euthanized by an overdose of sodium pentobarbital (Euthasol, 0.8 mL, i.p.; VetOne, Paris, France) and transcardially perfused with phosphate buffered saline (PBS) followed by 10% buffered formalin acetate. Brains were extracted and post-fixed in this solution for 24 hours followed by 48 hrs in a 30% sucrose solution. Brains were coronally sectioned at 40 μm on a cryostat. For the DREADDs experiment, sections were coverslipped with ProLong Gold Antifade Mountant with DAPI (Invitrogen, Carlsbad, CA, USA). In the quinolinic acid (QA) experiment, half of the collected sections were stained with cresyl violet and coverslipped with DPX mounting medium to verify lesion placement. After lesion confirmation, the remaining sections were processed on-slide for NeuN immunohistochemistry. Briefly, sections were post-fixed in 4% paraformaldehyde, washed three times for 5 min in 0.01 M phosphate-buffered saline (PBS), and permeabilized in 0.1 % Triton X-100 in PBS for 2 h at room temperature. Sections were then rinsed again in PBS and incubated for 36 h at 4°C with rabbit anti-NeuN primary antibody (1:100; Thermo Fisher Scientific). The following day, slides were washed three times for 5 min in 0.01 M PBS and incubated for 2 h at room temperature with an Alexa Fluor 488-conjugated anti-rabbit secondary antibody (1:500; Thermo Fisher Scientific). After final PBS washes, sections were coverslipped with ProLong Gold antifade mounting medium containing DAPI (Invitrogen). All tissue was visualized using a Nikon Eclipse Automated microscope.

To assess the placement of the inhibitory hM4Di DREADDs and size of the quinolinic acid lesion, 4-6 pictures of coronal sections of each brain at different AP were taken in the microscope. The images were overlayed with an illustrated anatomical diagram of the coronal section at the corresponding AP coordinate, adapted from *The Rat Brain in Stereotaxic Coordinates 6th Edition* (Paxinos and Watson 2007). The placement of inhibitory hM4Di DREADDs and eGFP control virus expression were visualized by digitally filtering images to show only the brightest regions based on a unique threshold set for each image to accurately represent its fluorescent expression pattern as seen through the microscope. Images from multiple brains were overlaid at 50% opacity to produce the schematic reconstruction. Quinolinic acid lesions are not brighter than surrounding tissue so the above method was not applicable. Lesions were manually highlighted using the paintbrush function of digital image processing software.

## Data Analysis

Statistical analyses were performed in R. Binary trial-by-trial choices were analyzed with logistic mixed-effects models, continuous outcomes were analyzed with linear mixed-effects models, and learning across sessions was analyzed with generalized additive models. For mixed-effects models, subjects were included as a random effect to account for repeated observations from the same individual. Generalized additive models were used when acquisition trajectories were expected to change nonlinearly over training. For logistic models, effects are presented as odds ratios and/or model-estimated probabilities of choosing the Informative option. Effects were considered statistically significant at *p* < 0.05, and values between 0.05 and 0.06 were treated as trends (see **Appendix 1** for a summary of models and follow-up contrasts).

## Results

### Chemogenetic inhibition of DMS did not change Information Preference, Latency, or Response Rates

A binomial mixed-effects model was used to test whether inhibition of the DMS affected the preference for the informative choice. Informative choice was modeled as a function of Group, Phase, and their interaction. Type III Wald *χ*^2^ test showed no evidence of Phase (*χ*^2^(1) = 0.02, *p*= 0.880), Group (*χ*^2^ (1) = 1.02, *p*= 0.312) or their interaction (*χ*^2^(1) = 0.09, *p*= 0.771). Thus, DMS inhibition did not change overall preference **(Fig 2-A)**.

**Figure 1.**
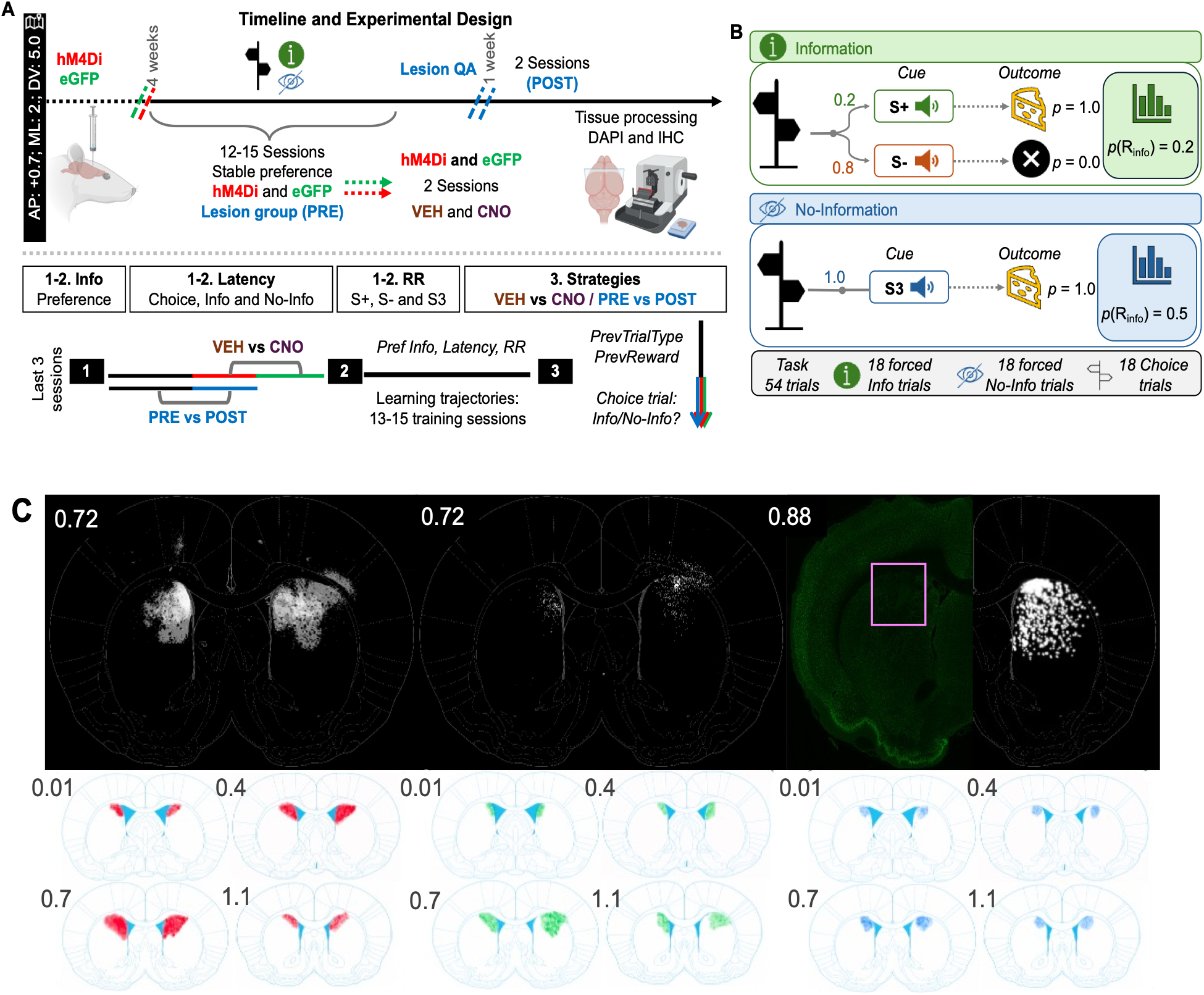
Experimental Timeline and Task Structure. **A (*top*)**. Experimental timelines for the DREADDs and Quinolinic Acid (QA) lesion experiments targeting the DMS. In the DREADDs experiment, subjects received bilateral infusions of either inhibitory hM4Di or control eGFP virus. After 4 weeks, animals started training on the information seeking task for up to 15 sessions, and were then tested following i.p. injections of either vehicle (VEH) or CNO (2 sessions per group, with 2-day washout). In the lesion experiment, rats were initially trained on the same task under similar conditions. Once preference had stabilized, they received bilateral QA infusions at the same DMS coordinates, and 1 week later tested during 2 sessions. All tissue was collected after behavioral testing ended for histological verification. **A.** Overview of the experimental timeline (top) and behavioral analyses (bottom) used to quantify preference for the Info option, latencies and responses rates, learning trajectories across training, and the influence of trial history on subsequent choice trials. **B**. Task structure. Each session consisted of 54 trials, equally divided into Choice, Forced Info and Forced No-Info trials. On choice trials, rats selected between an informative, which produced either S+ (20%, always rewarded) or S- (80%, never rewarded), and a non-informative option, which always produced S3 that was rewarded on 50% of trials. Forced trials followed the same contingencies, except that only one lever was available. Cues lasted 30 s and trials were separated by a 10 s intertrial interval. **C (top).** Representative coronal sections showing inhibitory hM4Di DREADD expression (left), eGFP control virus expression (center), and quinolinic acid (QA) lesion extent (right) at the anterior–posterior (AP) level of +0.7 mm from bregma. **C (bottom).** Schematic reconstructions of inhibitory hM4Di DREADD expression (red), eGFP control virus expression (green), and QA lesion extent (blue) across coronal levels spanning AP +0.3 to 1.08 mm from bregma.

**Figure 2.**
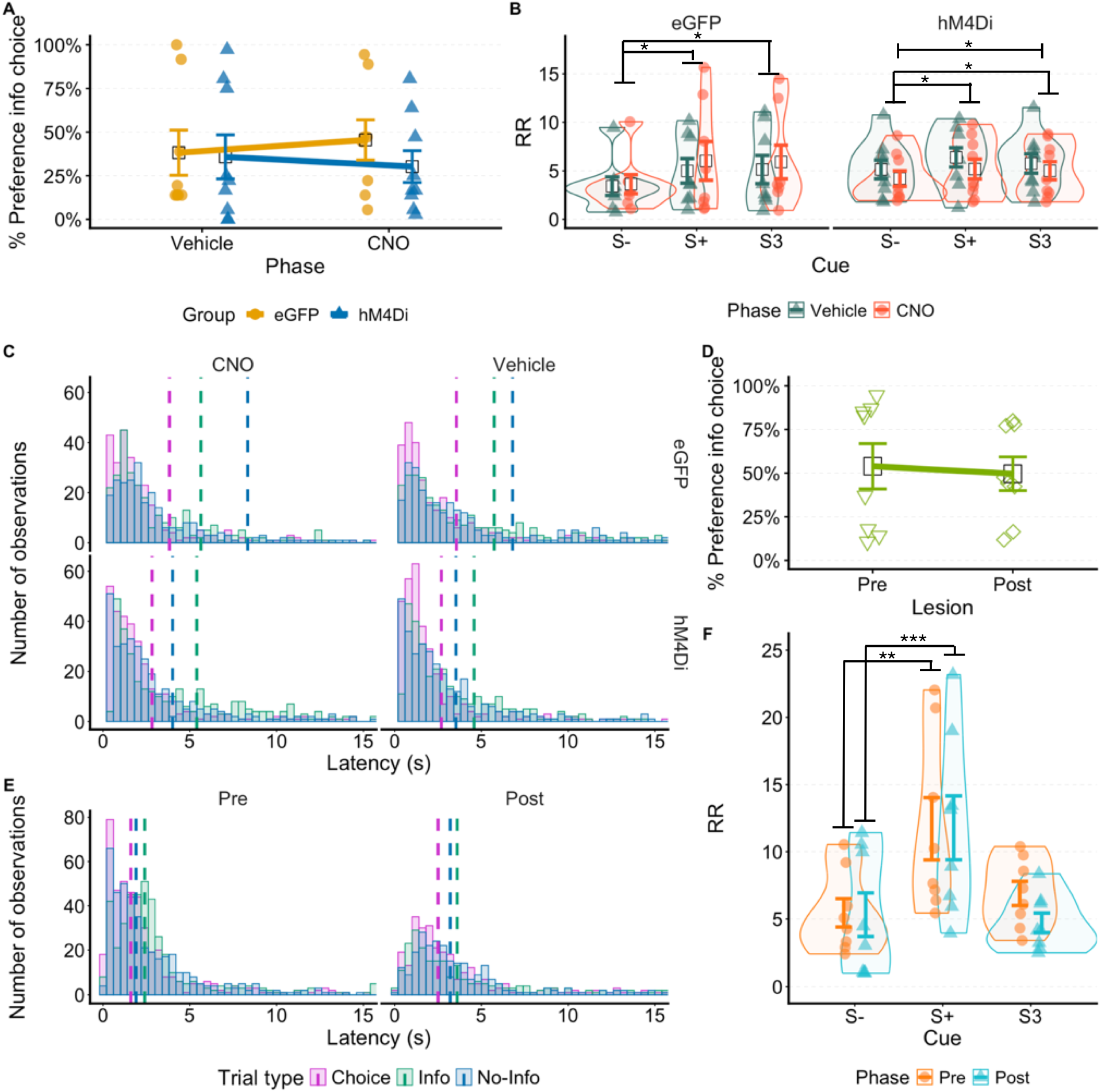
Chemogenetic inhibition and QA lesion of DMS did not affects Information Preference, with Latency and RR showing trial type and cue dependent tendencies. **A.** Individual data points are shown alongside Group means (squares) and SEM error bars. DMS inhibition did not change preference across phases **B.** RR as a function of Cue (S–, S+, S3) during CNO and Vehicle Phases. Violin plots show the distribution of RR values for each Group × Cue combination, with superimposed individual data points and group summary statistics (means ± SEM). DMS inhibition reduced overall RR (p = .034), with no evidence that this effect was specific to a particular cue. **C.** Distribution of Latencies separated by Group, Phase, and TrialType (Choice, Forced Info, Forced No-Info). Histograms display the frequency of observed Latencies, with dashed vertical lines indicating Group-level median latencies for each trial type. DMS inhibition did not change latencies. **D**. Preference for the informative option in the Lesion group during learning (Pre) and after lesion (Post). Individual data points are shown alongside group means (squares) ± SEM. No significant difference in preference was observed after lesion. **E.** Distribution of latencies separated by Phase, and TrialType in the Lesion Group. Latencies were marginally higher after lesion (p = .065) particularly for Forced Info trials. **F.** RR as a function of Cue (S–, S+, S3) during learning and post-lesion sessions. * p < .05. ** p < .01. *** p < .001.

Median latency was analyzed using a linear mixed-effects model with Group, Trial Type, Phase and their interaction as fixed effects, and Subject as random intercept. Type III F test showed a main effect of TrialType (F(2,75) = 3.99, *p*= 0.023), indicating that median latencies differed across Choice, Forced Info and Forced No-Info trials. There was no evidence of Group (F(2,15) = 1.56, *p*= 0.231), Phase (F(1,75) = 0.43, *p*= 0.515), or interactions (Group x Trialtype: F(2,15)= 1.22, *p*= 0.302; Group x Phase: F(1,75) = 0.01, *p*= 0.939; TrialType x Phase: F(2,15)= 0.02, *p*= 0.985; Group x Trialtype x Phase: F(2,75) = 0.08, *p*= 0.925), indicating that DMS inhibition did not change latencies across trial types **(Fig 2-C)**. Tukey-adjusted pairwise contrasts showed that latencies for Choice trials were significantly shorter than Forced No-Info trials (estimate = -2.06, SE = 0.81, *t*(75) = -2.55, *p*= 0.034). Although latencies for Choice trials were also shorter than Forced Info trials, this contrast was only marginally significant (estimate = -1.88, SE= 0.81, *t*(75) = -2.33, *p*= 0.058), while no significant differences were observed between Forced Info and Forced No-Info latencies (estimate = -0.18, SE = 0.81, *t*(75) = -0.22, *p*= 0.933).

Response rates during Vehicle and CNO sessions were analyzed using a linear mixed-effects model on log-transformed response rates, with Cue, Group, Phase, and their interactions as fixed effects, and subject-specific random intercepts and slopes for Cue and Phase. Type III tests showed a main effect of Cue (F(2, 15.4) = 4.26, *p*= .034), and a Group × Phase interaction (F(1, 17.5) = 6.62, *p*= .019) **(Fig 2-B)**. There was no evidence for a Cue × Group × Phase interaction (F(2, 3618.1) = 0.29, *p*= .749). Tukey-adjusted Cue contrasts, averaged over Group and Phase, indicated that response rates were lower for S− than S+ (estimate = −0.269, SE = 0.101, z = −2.66, p = .0215), and lower for S− than S3 (estimate = −0.245, SE = 0.089, z = −2.76, p = .0161). S+ and S3 did not differ (estimate = 0.024, SE = 0.071, z = 0.33, p = .940). Phase contrasts within each group showed that CNO did not significantly alter RR in controls (estimate = 0.085, SE = 0.070, z = 1.21, p = .225), but reduced RR in hM4Di animals (estimate = −0.164, SE = 0.067, z = −2.46, p = .014). Overall, RR were lower for S− than for S+ and S3 cues, and DMS inhibition reduced overall RR without evidence for cue-specific modulation (**Fig 2-B**).

Taken together, response rates were lower during S− than during S+ or S3, whereas response latencies were shorter on Choice than on Forced No-Info trials; similar to what has been reported in previous research (González et al. 2023). However, DMS inhibition did not reliably alter informative choice preference or response latencies. Instead, it reduced response rates without evidence of cue-specific modulation. Suggesting that DMS inhibition influences behavioral responding without necessarily altering the preference for information.

### Lesion of the DMS did not change Info preference, with latencies and RR indicating reduced overall responding

Info choice in lesion animals was analyzed using a binomial generalized linear mixed-effects model comparing the last two sessions of learning and two sessions after lesion. Phase was included as a fixed effect, with subject-specific random intercepts and Phase slopes. Type III Wald χ² tests showed no evidence for an effect of Phase (χ²(1) = 0.27, *p*= .605). The post-lesion versus learning contrast was not significant (OR = 0.73, z = −0.52, *p*= .605). Thus, there was no evidence of overall change in informative preference after DMS lesions (**Fig 2-D**).

Median response latencies in lesion animals were analyzed using a linear mixed-effects model with TrialType, Phase, and their interaction as fixed effects, and Subject as a random intercept. There was no evidence for a main effect of TrialType (F(2, 35) = 1.86, *p*= .170), or for a TrialType × Phase interaction (F(2, 35) = 0.70, *p*= .506). Phase showed a marginal trend (F(1, 35) = 3.64, *p*= .065), with longer latencies during post-lesion than training sessions. Overall, the data suggest a non-significant trend toward longer overall post-lesion latencies (**Fig 2-E**).

Finally, Response Rates in lesion animals were analyzed using a linear mixed-effects model on log-transformed RR, with Cue, Phase, and their interaction as fixed effects, and Subject as a random intercept. Type III tests showed a main effect of Cue (F(2, 33.14) = 19.67, *p* < .001), and Phase (F(1, 33.16) = 4.47, *p*= .042) (**Fig 2-E**). The Cue × Phase interaction was not supported (F(2, 33.14) = 0.70, *p*= .502), indicating no evidence that post-lesion changes in response rate depended on cue. Tukey-adjusted contrasts showed that, during learning sessions, RR were higher for S+ than S− (estimate= 0.726, SE= 0.212, *t*(33.6) = 3.43, *p*= .0045), whereas S+ versus S3 did not reach significance (estimate= 0.479, SE= 0.212, *p*= .0756). During post-lesion sessions, RR were still higher for S+ than S− (estimate= 1.042, SE= 0.194, *t*(33.0) = 5.38, *p* < .001), but now higher for S+ than S3 (estimate= 0.757, SE= 0.194, *t*(33.0) = 3.91, *p*= .0012). S− and S3 did not differ within either phase. Phase contrasts within each cue showed no significant pre/post-lesion difference for any cue (S+: estimate = 0.046, SE = 0.212, *p*= .829; S−: estimate = 0.362, SE = 0.194, *p*= .071; or S3: estimate = 0.324, SE = 0.194, *p*= .104). Overall, lesion animals showed cue-dependent RR and an overall reduction in responding after lesion, without evidence for cue-specific post-lesion modulation (**Fig. 2-F**).

### Info preference, response latencies and rates changed across the training but were comparable between groups by the end of it

Info choice across learning sessions was analyzed using binomial GAMs. Session smooths were significant for all groups, indicating nonlinear changes in Info preference across training (eGFP: edf = 4.41, χ² = 53.15, *p* < .001; hM4Di: edf = 2.98, χ² = 15.04, *p*= .0039; and Lesion: edf = 5.79, χ² = 74.28, *p* < .001). Group-specific trajectories differed in overall shape, but there was no evidence that hM4Di or Lesion groups differed from eGFP in overall Info preference across training (hM4Di vs eGFP: β = 0.26, SE = 0.41, *z* = 0.63, *p* = .527; Lesion vs. eGFP: β = 0.55, SE = 0.42, *z* = 1.32, *p* = .187) (**Fig 3-A**).

**Figure 3.**
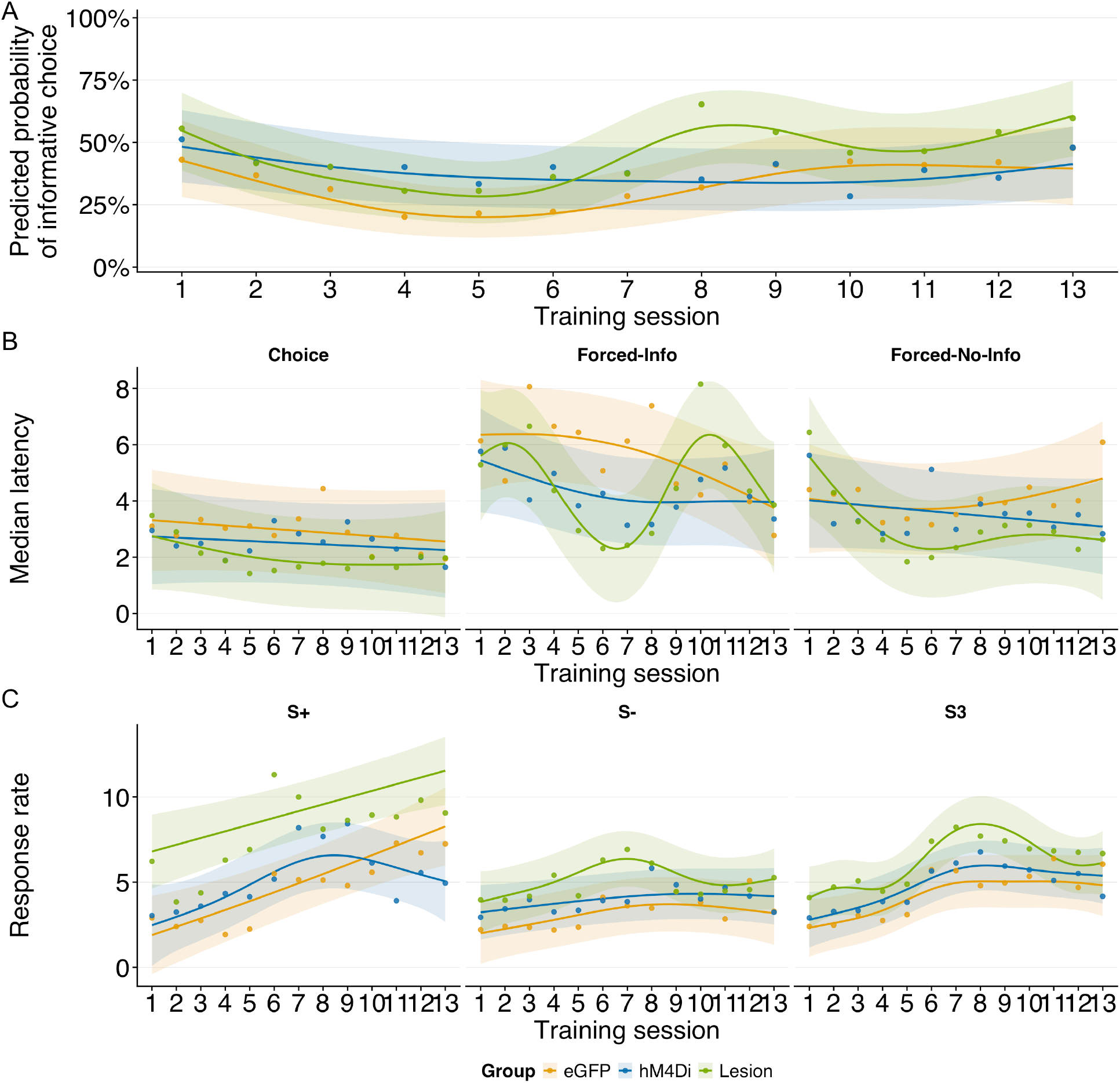
Info preference, latency, and response rate trajectories varied across groups during learning but stabilized before DMS manipulations. **A.** Info-option preference followed group-specific nonlinear learning trajectories before DMS manipulations. Points show observed group means, lines show GAM-estimated probabilities, and shaded bands indicate 95% confidence intervals. Although group-specific smooths indicated different nonlinear acquisition trajectories, Tukey-adjusted contrasts at selected training sessions did not detect pairwise group differences. **B.** Latencies were longer for Forced Info than for Choice trials, and session-dependent changes were most evident in Forced Info and Forced No-Info trials, particularly in Lesion animals. **C.** RR were cue dependent, with S+ and S3 trajectories changing across training.

Median response latency during learning was analyzed using Gaussian GAMs. Median latencies were longer for Forced Info trials than for Choice trials (β = 2.63, SE = 0.43, *t* = 6.17, *p* < .001), and longer for Forced No-Info trials than for Choice trials (β = 1.09, SE = 0.43, *t* = 2.56, *p* = .011). Session-dependent latency changes were concentrated in Forced Info trials in the eGFP group (edf = 1.76, F = 3.72, *p* = .022), and in Forced Info trials (edf = 4.78, F = 4.15, *p* < .001), and Forced No-Info trials in the Lesion group (edf = 2.82, F = 3.23, *p* = .015). There was no difference between hM4Di or Lesion groups and eGFP across training (**Fig 3-B**). Tukey-adjusted contrasts showed no between-group differences in Choice or Forced No-Info trials across learning. No between-group latency differences were observed in the final training sessions within any trial type.

Cue-specific RR across learning sessions were analyzed using Gaussian GAMs. Session smooths indicated RR changes in the Cue × Group interaction. RR to S+ and S3 changed significantly across training in all groups (S+, eGFP: edf = 1.12, F = 15.62, *p* < .001; hM4Di: edf = 2.55, F = 3.81, *p* = .010; and Lesion: edf = 1.00, F = 13.20, *p* < .001. S3, eGFP: edf = 3.33, F = 10.19, *p* < .001; hM4Di: edf = 3.42, F = 12.39, *p* < .001; and Lesion: edf = 5.13, F = 12.06, *p* < .001). In contrast, RR to S− showed significant session-dependent changes only in the Lesion group (edf = 3.76, F = 3.55, *p* = .005). Furthermore, average RR were dependent to group and cue. Relative to the eGFP group, the hM4Di showed no difference in RR to S+ (β = 0.09, SE = 1.18, *t* = 0.07, *p* = .943). However, the Lesion group showed higher RR that the eGFP for the S+ (β = 4.20, SE = 1.21, *t* = 3.45, *p* < .001), and reduced for S− (β = −2.15, SE = 0.71, *t* = −3.02, *p* = .0026), and S3 (β = −2.16, SE = 0.69, *t* = −3.14, *p* = .0018). Overall, RR were cue-dependent and changed across learning.

### DMS inhibition reduced informative choice relative to learning where latencies predicts informative preference differently depending on the previous choice

A logistic trial-by-trial mixed-effects model was fitted to determine whether current informative choice was predicted by either the previous cue or the previous reward of the preceding choice trial. Current informative choice was modeled as a binary outcome using logit link. Fixed effects included previous reward, previous cue, phase, viral group, and two-way interactions among the predictors. Phase included the final two learning sessions (baseline) together with the Vehicle and CNO tests sessions. The model also included subject-specific random intercepts and random slopes for previous reward to account for repeated observations and individual variability in reward history effects.

Current informative choice was not associated with whether the preceding Choice trial was rewarded (χ²(1) = 0.00, *p* = .984), nor that this association also varied by Phase (χ²(2) = 0.08, *p* = .961), or Group (χ²(1) = 0.61, *p* = .435). The model did show a Phase × Group interaction (χ²(2) = 18.11, *p* < .001) (**Figure 4-D**), indicating that informative choice varied across phases differently by viral group, regardless of the outcome of the previous choice trial. Post-hoc contrasts showed that control animals had higher informative choice during CNO than Vehicle (OR = 0.58, *p* = .044), whereas DMS inhibition showed lower informative choice during CNO than learning (OR = 2.24, *p* = .0019), with a significant trend relative to Vehicle (OR = 1.70, *p* = .068). Besides, current informative choice was also not associated with the previous choice (χ²(1) = 2.28, *p* = .131), Phase (χ²(2) = 0.07, *p* = .967), or Group (χ²(1) = 0.52, *p* = .472). Consistent with the previous results, this model also retained a Phase × Group interaction (χ²(2) = 16.19, *p* < .001) (**Fig 4-C**), indicating that informative choice varied across phases differently by viral group, regardless of the previous election. Post-hoc contrasts showed that, informative choice was marginally higher in controls during CNO than Vehicle (OR = 0.59, *p* = .063). However, DMS inhibition reduced preference for informative choice during CNO than learning (OR = 2.19, *p* = .0025), but not relative to Vehicle (OR = 1.64, *p* = .085). Thus, these results indicate that opposite patterns of informative preference were present in control and experimental animals, and that this effect was not associated with previous choice-trial reward nor previous choice type.

**Figure 4.**
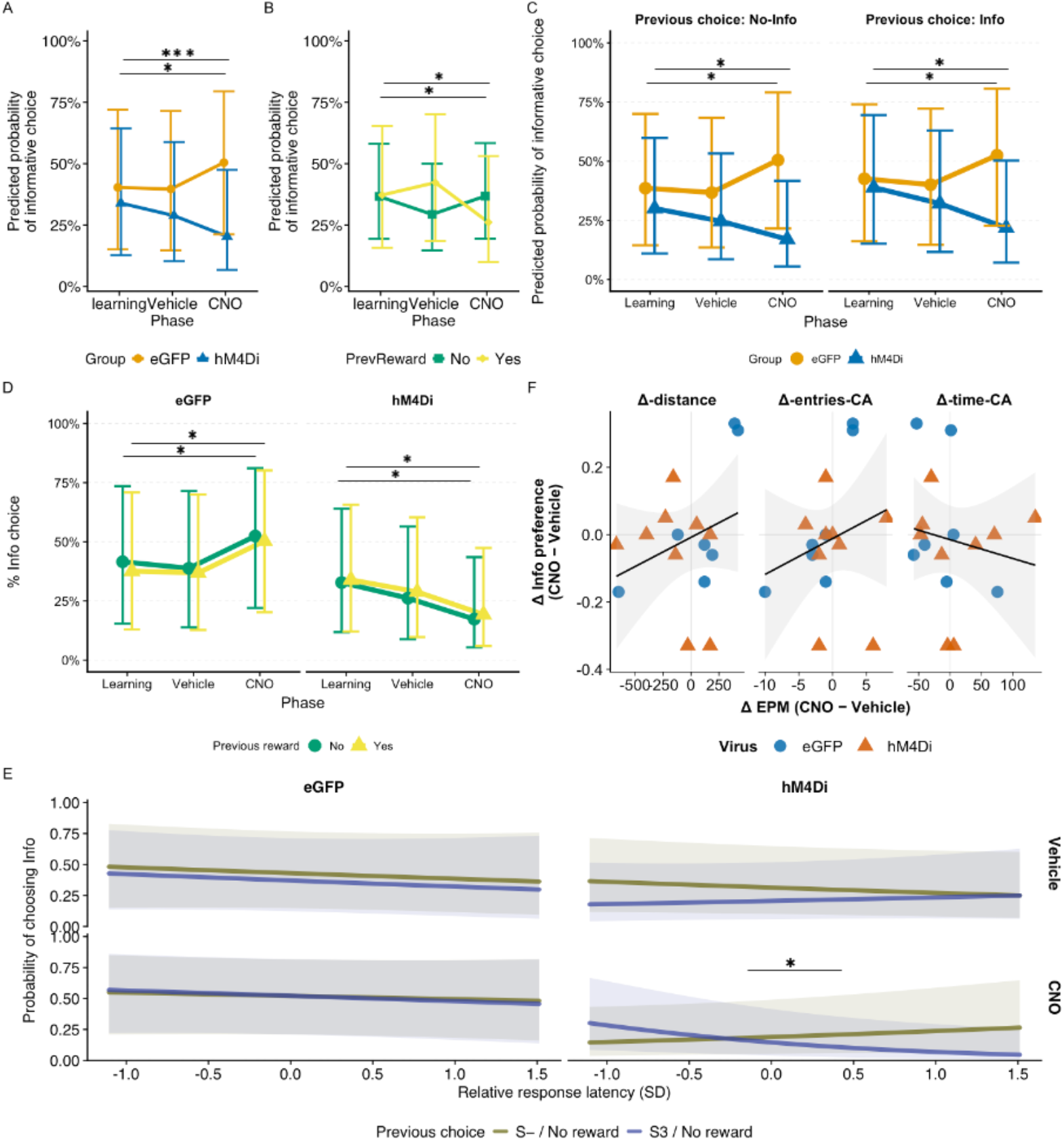
DMS historically shapes how information choice is behaved without changing the overall preference for information. **A.** Control animals showed stable informative choice from learning to Vehicle and increasing under CNO, whereas hM4Di animals showed a progressive reduction across phases (p < 0.001). **B.** Estimated marginal probabilities for the Previous Reward × Phase was marginally significant. **C-D**. Exploratory Choice-trial history analyses. Model-estimated probabilities of informative choice are shown across learning, Vehicle, and CNO phases for eGFP and hM4Di animals. Panel C shows current informative choice grouped by whether the preceding Choice trial was Info or No-Info, whereas panel D shows current informative choice grouped by whether the preceding Choice trial was rewarded or not. The increase for info preference in controls and its reduction in hM4Di animals was preserved across both analyses, while neither previous choice-trial reward nor previous choice type showed evidence of predicting current informative choice or modulating the Phase × Group pattern. Points represent estimated marginal probabilities, and error bars indicate 95% confidence intervals back-transformed from the logit scale. **E.** Response latency and informative choice across treatment phase and viral group. Model-estimated probability of choosing the informative option is plotted as a function of relative response latency (negative values = faster; positive values = slower responses) for Vehicle and CNO phases in eGFP and hM4Di rats. Solid lines represent trials preceded by S−/No reward or S3/No reward; shaded bands indicate 95% CIs. Controls showed a consistent negative latency–choice association across phases and preceding contexts. In hM4Di rats, the pattern differed under CNO: following S3/No reward, longer latencies were associated with lower probability of choosing Info, whereas the relationship following S−/No reward was in the opposite direction. These slopes differed significantly under CNO (*p* = .0495)**. F.** Associations between EPM change scores and changes in Info preference. Scatterplots show Vehicle to CNO changes in Info preference as a function of individual EPM change measures. Pearson correlations did not provide evidence of associations between ΔInfo preference and any EPM measure.

To examine whether the relationship between informative choice and response latency in current Choice trials depended on recent trial history, separate binomial generalized linear mixed-effects models were fitted for the eGFP and hM4Di groups. The probability of choosing the informative option was modeled as a function of current-trial latency, Phase (Vehicle, CNO), and the cue–reward of the preceding Choice trial (PrevChoice), including all interactions, with a random intercept for Subject. PrevChoice contained the four combinations observed in the task: S+/Reward, S−/No reward, S3/Reward, and S3/No reward. Latency was standardized relative to each animal’s latency within Phase, such that positive values represented relatively slower responses.

In control animals, there was a significant association between informative choice and response latency (χ²(1) = 6.24, p = .013). Longer response latencies were overall associated with lower odds of choosing the informative option (β = −0.45, SE = 0.18; OR ≈ 0.64) (**Fig 4, C–left**). However, this association did not significantly differ between Vehicle and CNO (χ²(1) = 0.37, p = .545), or across previous choices (χ²(3) = 2.73, p = .436). The Latency × Phase × PrevChoice interaction was also not significant (χ²(3) = 3.92, p = .270), indicating that CNO did not altered the choice-latency relationship as a function of the preceding choice.

In hM4Di animals, there was no association between informative choice and latency (χ²(1) = 1.03, p = .309), and neither Latency × Phase (χ²(1) = 1.78, p = .182), nor Latency × PrevChoice (χ²(3) = 1.77, p = .621) was significant. In contrast, the Latency × Phase × PrevChoice interaction was significant (χ²(3) = 8.42, p = .038), indicating that the relationship between informative choice and latency changed across Vehicle and CNO differently depending on the preceding Choice trial. The strongest effect occurred under CNO following an S3/No reward trial. In this condition, longer response latencies were associated with lower odds of choosing Info (β = −0.84, SE = 0.39, 95% CI [−1.61, −0.07], p = .032; OR = 0.43) (**Fig 4, C–right**). Thus, each 1-SD increase in relative latency was associated with approximately 57% lower odds of choosing the informative option. The follow-up contrasts showed that under CNO the latency slopes following S−/No-reward and S3/No-reward differed significantly (Δβ = 1.13, SE = 0.47, 95% CI [0.21, 2.05], p = .0165). The analogous comparison under Vehicle was not significant (p = .294). Comparisons holding reward constant between S+/Reward and S3/Reward, as well as the comparison of Reward versus No reward within S3, were not supported in either Phase.

Taken together, controls showed a general association between a lower probability of choosing the informative option and longer response latencies, with no evidence of modulation by drug or the preceding context. Under DMS inhibition, however, this relationship became context dependent: following a non-rewarded S3 trial, longer latencies were associated with lower informative choice, whereas following a non-rewarded S− trial the association was in the opposite direction. This pattern suggests that under DMS inhibition, the relationship between informative choice and response latency depends on the specific preceding context.

### EPM scores were not associated with Info preference

Pearson’s correlations were used to examine whether Vehicle to CNO changes (refer as ΔInfo) in Info preference were associated with EPM measurements (distance travel, time arms, entries to arm). These analyses did not provide evidence of significant associations between ΔInfo preference and any EPM change measure (Δdistance, *r* = .303, 95% CI [−.226, .695], *p* = .254; Δclosed-arm entries, *r* = .242, 95% CI [−.288, .659], *p* = .366; Δopen-arm entries, *r* = .120, 95% CI [−.400, .581], *p* = .659; Δclosed-arm time, *r* = −.164, 95% CI [−.610, .361], *p* = .543; and Δopen-arm time, *r* = .116, 95% CI [−.403, .579], *p* = .668). Thus, changes in EPM performance did not show clear evidence of covariation with changes in Info preference due to DMS inhibition, suggesting that preference for info choice was not mediated by anxiety-like behaviors or motor impairments.

## Discussion

The present study examined the contribution of the dorsomedial striatum (DMS) to non-instrumental information-seeking through chemogenetic inhibition and excitotoxic lesions. Both manipulations reduced response rates, whereas neither produced a detectable overall shift in informative choice. We interpret this convergence as evidence that the contribution of the DMS extends beyond the selection of informative alternatives to instead the behavioral expression of learned reward associations. Training revealed nonlinear trajectories of informative choice, and no detectable differences between groups by the end of acquisition. Despite experiencing identical contingencies, animals developed individual patterns of Info and No-Info preference, suggesting that their choices may reflect different sensitivities to reward probability and information-seeking behaviors. This interpretation is consistent with evidence of suboptimal choice under comparable reinforcement arrangements (Cunningham & Shahan, 2019; González et al., 2020; Hinnenkamp et al., 2017; Stagner & Zentall, 2010) and information seeking in rats when expected rewards are matched across alternatives (Ajuwon et al. 2023). Meanwhile, response rates increased across training, particularly during S+ and S3, indicating that the behavioral expression of learned reward associations developed alongside choice preferences. Together, these patterns suggest that acquisition involved more than establishing a stable allocation of choices. Animals progressively differentiated their responses to predictive signals while maintaining individual preferences between alternatives that differed in both information and expected reinforcement.

In general, Informative choice declined from baseline to CNO in hM4Di animals, whereas the opposite was true for control animals. Although the Group × Phase interaction was significant, the direct vehicle–CNO comparison did not establish a differential treatment effect on choice. The main finding was observed in response rates. DMS inhibition reduced responding relative to vehicle, with a significant Group × Phase interaction and no evidence that this reduction differed among S+, S−, and S3. This pattern points to a broader change in responding during learned reward-associated events. Pavlovian studies have shown that learning to predict reward and assigning incentive value to its associated signals are distinguishable processes. Flagel et al. (2011) showed that rats can acquire reward-predictive associations while expressing different conditioned responses, reflecting differences in the motivational properties attributed to those signals. Extending this perspective to instrumental behavior, Cartoni et al. (2016) reviewed evidence that reward-associated stimuli can influence both the selection and vigor of learned actions. These findings suggest that responding during predictive signals reflects more than their informational content, potentially involving motivational processes that shape how learned associations are expressed through behavior. Evidence from information-choice tasks further indicates that the behavioral expression of these associations is sensitive to neural manipulation. In a similar paradigm, optogenetic inhibition of the anterior cingulate cortex reduced reward seeking during S+ (González et al., 2025). In contrast, DMS manipulation produced a broader reduction across cues, suggesting a contribution to the overall expression of learned responding rather than a selective alteration of behavior associated with a particular predictive outcome. Generalized changes in response vigor remain a competing explanation but unlikely, given that we did not observed changes in locomotor activity in the EPM.

Choice–latency relationships revealed a further distinction in how previous experience was associated with subsequent behavior. In controls, longer response latencies were generally associated with lower odds of informative choice, independently of pharmacological condition or preceding choice. In hM4Di animals, by contrast, this relationship depended jointly on pharmacological condition and previous experience. Under CNO, longer latencies were associated with lower informative choice following S3/No reward, whereas a different relationship emerged following S−/No reward. The contrast is particularly informative because both histories involved reward omission, yet differed in the predictive significance of the preceding signals and their associated reinforcement contingencies. These findings suggest that the relationship between response timing and alternative selection may be sensitive to the learned context in which previous outcomes were experienced, rather than reward history alone. This interpretation resonates with evidence that corticostriatal circuits support history-guided behavioral adjustment (Kőszeghy et al. 2025), raising the possibility that anterior DMS activity contributes to the contextual organization of learned choices. Although this hypothesis requires further investigation, the present findings identify a behavioral relationship that remains obscured when informative choice and response timing are examined independently.

The lesion experiment strengthens the central observation. DMS lesions also reduced responding during predictive cues without a detectable shift in informative choice. This convergence is relevant to the functional heterogeneity of the DMS. Anterior and posterior territories differ in outcome-sensitive instrumental control (Yin et al. 2005), while dorsal striatal integrity contributes to previously acquired discriminations (Featherstone and McDonald 2005)and learned action organization (Kono et al. 2023). Evidence from information-seeking tasks adds a more specific comparison: Chemogenetic inhibition of the ACC destabilized informative preferences without detectable changes in response rates (González et al., 2024). Our manipulations revealed a contrasting behavioral profile, with reduced response rates but no detectable overall choice shift. These findings show that different interventions can reveal changes in distinct components of information-related behavior. Together with evidence implicating cortico–basal ganglia networks in information seeking (White et al. 2019; Bromberg-Martin and Monosov 2020), they support examining the behavioral contributions of these circuits beyond overall preference.

Together, our findings identify the anterior DMS as a contributor to responding during learned reward-associated cues, with chemogenetic inhibition and excitotoxic lesions reducing response rates without a detectable overall shift in informative choice. The context-dependent associations between response latency and alternative selection further reveal that previous task experience relates to behavioral dimensions not captured by choice proportions alone. Rather than establishing a general role for the anterior DMS in information valuation, these findings place its clearest contribution in the control of responding during the signals that follow a decision.

## Acknowledgements

Corresponding author address: 3203 SE Woodstock Blvd, Portland, OR 97202

## CRediT author statement

VVG: Conceptualization, methodology, software, formal analysis, resources, data curation, writing-original draft, supervision.

DLP: Software, formal Analysis, investigation, data curation, writing-original draft

AS: Conceptualization, methodology, investigation, writing-original draft

CW: Methodology, investigation, formal analysis, data curation, writing-original draft

SK: Investigation, data curation.

